# Ribosome availability shapes translation in space and time during embryogenesis

**DOI:** 10.64898/2026.12.11.773209

**Authors:** Pierre Bensidoun, Sophie Theis, Charlene Clot, Laurence Berry, Antonio Trullo, Morgane Verbrugghe, Aloïs Wallee, Timothy E Saunders, Mounia Lagha

**Affiliations:** Institut de Génétique Moléculaire de Montpellier, University of Montpellier, Montpellier, France; Warwick Medical School, University of Warwick, Coventry, CV4 7AL, United Kingdom; Biocampus, Laboratory of Pathogens and Host Immunity, University of Montpellier, Montpellier, France

**Author notes:** Corresponding authors: Pierre Bensidoun and Mounia Lagha.

## Abstract

How cells allocate translational resources in space and time to meet changing demands for protein synthesis remains a fundamental question in gene expression regulation. Zygotic genome activation (ZGA) provides a powerful context in which to address this question, as the embryonic transcriptome rapidly expands. Here, using single-molecule imaging in early *Drosophila* embryos, we show that translational activity is shaped by both the spatial organisation of the translational machinery and the changing balance between mRNA abundance and ribosome availability. Individual molecules of the same mRNA exhibit distinct translation kinetics in the apical and basal cytoplasm, with higher translational efficiency in the basal compartment, where ribosomes and rough endoplasmic reticulum are enriched. Translational efficiency progressively decreases during ZGA, a decline that is alleviated by inhibiting zygotic transcription. Conversely, an acute increase in mRNA abundance rapidly suppresses translation. Together, these findings support a model in which the expanding pool of zygotic transcripts competes for a finite and spatially heterogeneous pool of maternal ribosomes, coupling translational activity to the spatial organisation of the cytoplasm and the evolving demands of the embryonic transcriptome. Our findings highlight ribosome availability as an additional dimension of translational regulation, acting alongside transcript-specific regulatory mechanisms to shape protein synthesis during development.

## Introduction

Protein synthesis is governed not only by the regulatory properties of individual mRNAs^1,2^ but also by their access to a shared pool of spatially heterogeneous translational resources. Emerging evidence suggests that the spatial organisation of the translational machinery can shape local protein synthesis. In polarised intestinal epithelial cells, for example, asymmetric ribosome distribution establishes distinct translational environments that can be dynamically remodelled in response to external cues^3^. Whether similar principles operate during rapid developmental transitions remains unknown.

The maternal-to-zygotic transition (MZT) represents a fundamental shift in animal development, during which control of gene expression progressively passes from maternally deposited products to the zygotic genome^4^. In *Drosophila*, this transition culminates in a major wave of zygotic genome activation (ZGA), accompanied by extensive remodelling of the embryonic transcriptome through the synthesis of zygotic mRNAs and the degradation of maternal transcripts^5,6^. Although the transcriptional regulation of this transition has been extensively characterised^7,8^, how the maternal translational machinery accommodates these rapid changes in mRNA abundance remains poorly understood. This question is particularly relevant in the early *Drosophila* embryo, where thousands of nuclei share a common cytoplasm, yet mRNAs and proteins exhibit highly localised distributions^9-11^. Such spatial organisation raises the possibility that protein synthesis depends not only on transcripts sequences but also on their local access to translational resources.

Here, combining single-molecule translation imaging, lattice light-sheet microscopy, ultrastructural analysis and experimental manipulation of mRNA abundance, we uncover a spatially heterogeneous translational landscape in the early *Drosophila* embryo. We identify a basal translation-enriched domain characterised by increased ribosome abundance and faster translation kinetics. We further show that translation progressively declines during ZGA and can be modulated by altering the balance between mRNA abundance and available translational resources. Together, our findings reveal how the spatial organisation and limited availability of shared translational resources shape gene expression during early embryogenesis.

## Results

### Subcellular localization shapes mRNAs translation efficiency

Previous work from our lab reported that *twist* mRNA (*twi*) showed differential translation efficiencies depending on their subcellular localization^12^. We thus first investigated if this spatial heterogeneity in translation represents a *twi*-specific regulatory mechanism or a more general feature of mRNA translation in the early fly embryo. Following fertilisation, the *Drosophila* embryo undergoes successive rounds of rapid and synchronous nuclear divisions, referred to as nuclear cycles (nc). At this early stage of development, the embryo consists of a unique layer of epithelial ‘‘pseudo cells’’, initially only partially separated by a cellular membrane apically (Fig.1a). Although some mRNAs are uniformly distributed across apical and basal compartments, numerous studies reported a strong apical enrichment for many transcripts^13-15^. We thus asked if apical mRNA localisation would affect translation efficiency. To tackle this question, we employed the SunTag imaging method (Fig.1b; Fig.S1 a,b), amenable for quantification of translation efficiency per single mRNA molecule^12,16-20^.

We selected five zygotically expressed mRNAs: *snail* (*sna*), *even-skipped* (*eve*), *twi, Krüppel* (*Kr*), and *insulin-like peptide 4* (*ilp4*). Among these, *sna, eve, twi*, and *Kr* encode key transcription factors involved in embryonic patterning. These mRNAs display distinct subcellular localisation patterns: *sna* and *eve* mRNAs are predominantly enriched in the apical compartment, whereas *twi, Kr*, and *Ilp4* mRNAs exhibit more uniform distributions between the apical and basal compartments (Fig. S1c). Each SunTag reporter retained the endogenous untranslated regions (UTRs) of the corresponding gene. To monitor the translation of long mRNAs (∼3 times longer than mRNAs encoding transcription factors), we also generated a *SunTag-lacZ* reporter flanked by the *eve* 5′ and 3′ UTRs.

Consistent with previous studies identifying apical localisation signals within the 3′ UTRs of pair-rule transcripts^13^, the *SunTag-lacZ* reporter localises apically, demonstrating that the *eve* UTRs are sufficient for apical mRNA targeting (Fig. S1c). A 32×SunTag array was inserted in-frame, upstream of the coding sequence together with a 24×MS2 array into the 3′ UTR, generating dual-labelled reporters for *twi, ilp4*^*12*^ with *sna, eve, Kr*, and *lacZ*, collectively referred to as *SunTag-geneX-MS2* reporters. This dual-tagging strategy enabled the visualisation of individual mRNA molecules by smFISH (with *SunTag* or *MS2* probes) and of their nascent peptide chains by immunofluorescence using an anti-GCN4 antibody recognising the SunTag epitopes (Fig.1b-c). GCN4 spots colocalising with *SunTag* or *MS2* RNA spots correspond to single translating mRNAs, hereafter referred to as polysome. These polysome signals disappeared after a 20 min treatment with the translation inhibitor homoharringtonine (HHT; Fig.1d and Fig. S1d). In both controls and upon HHT treatment, mature proteins showed the expected nuclear localisation for transcription factors (Sna, Twi, Eve and Kr).

Using this IF-smFISH imaging approach and an image analysis pipeline with a software we benchmarked (see Methods, Fig.S1e), we quantified single-molecule translation efficiencies in the apical and basal compartments. We found that the intensity of the polysome signal was on average higher in the basal compartment for all six transcripts analysed, whereas the intensity of the RNA (*MS2*) signal, was comparable between compartments in early to mid nc14 embryo (Fig. 1e,f). To exclude the possibility that translation sites represented mRNA degradation intermediates, we compared the colocalisation of 5′ and 3′ probe signals (Fig. S1f-h). Both probe sets showed strong colocalisation and comparable overlap with polysome signals in both compartments, arguing against compartment-specific mRNA degradation. Together, these results show that the stronger basal polysome signal reflects increased translation efficiency.

**Figure 1:**
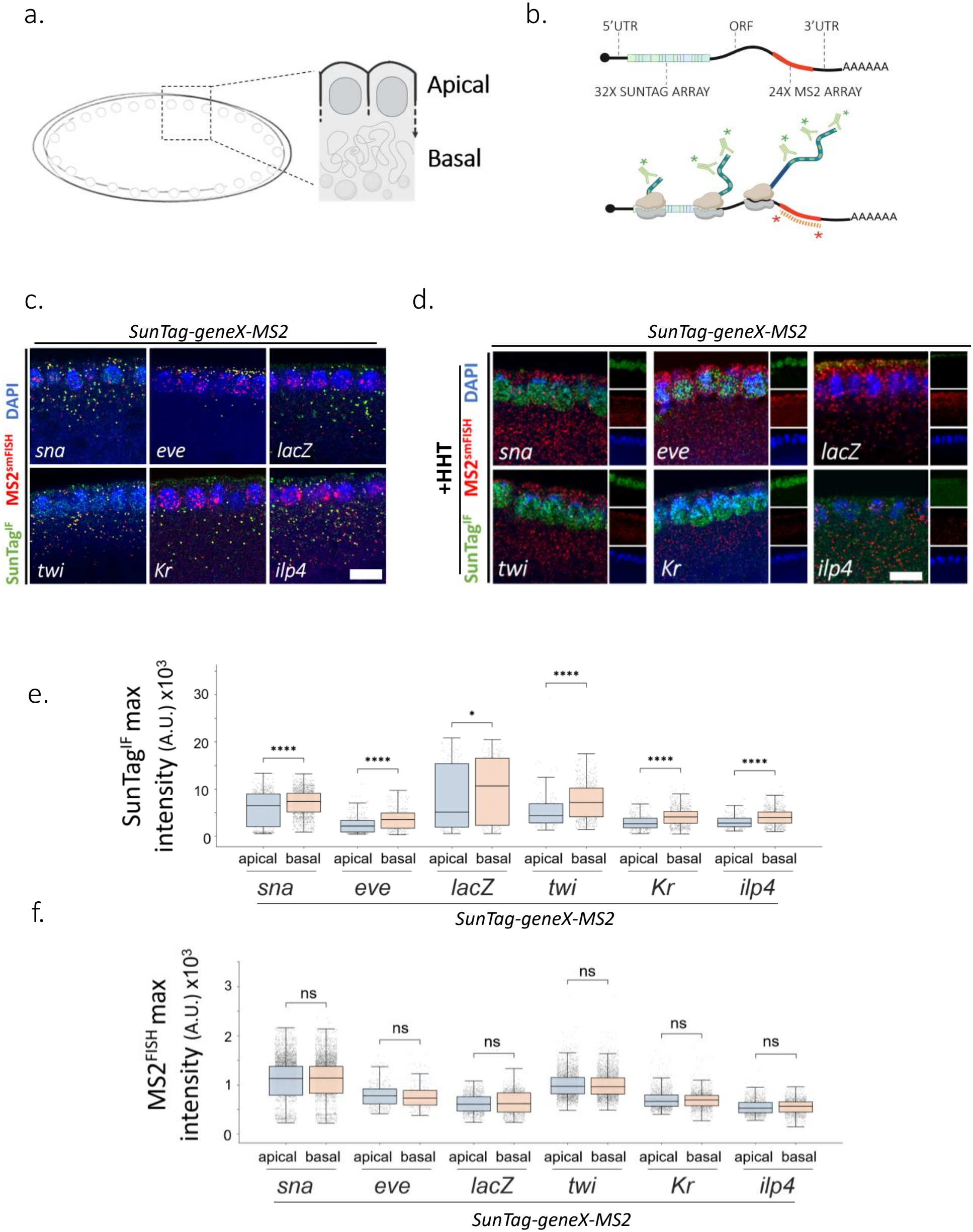
Subcellular localization shapes mRNAs translation efficiency. (a) Schematic representation of a syncytial embryo (sagittal view), with nuclei located at the cortex, delimiting the apical and basal compartments. (b) Dual SunTag and MS2 tagging strategies enabling nascent peptide detection (green stars) and direct mRNA detection by smFISH (red stars). (c) smFISH-IF with GCN4 antibody (referred to as SunTag IF) and MS2 probes in embryos expressing *SunTag-sna, SunTag-twi, SunTag-eve, SunTag-Krüppel, SunTag-ilp4*, and *SunTag*-*lacZ* transgenes (scale bar: 20 μm, contrast adjusted to polysome brightness). (d) SunTag IF and smFISH detection in embryos treated with Homoharringtonine (HHT) (scale bar: 20 μm). (e-f) SunTag IF and smFISH single-molecule maximum intensities. Apical vs. basal difference was assessed independently for each gene using a two-sided Mann-Whitney U test (**** p < 0.0001; * p < 0.05; ns: not significant).

### Translation kinetics differ between embryonic compartments

To visualise the translation of newly transcribed zygotic mRNAs in living embryos, we combined the SunTag system with lattice light-sheet microscopy. Maternal deposition of the fluorescent SunTag detector, scFv–msGFP2^21^, allowed us to track individual polysomes across successive nuclear cycles (Fig. 2a and Fig. S2a). We observed a sharp increase in the number of detectable *SunTag-sna* or *SunTag-twi* polysomes within just a few minutes upon entry into nc14, revealing the rapid onset of translational activity at the time of ZGA (Fig. 2b).

**Figure 2:**
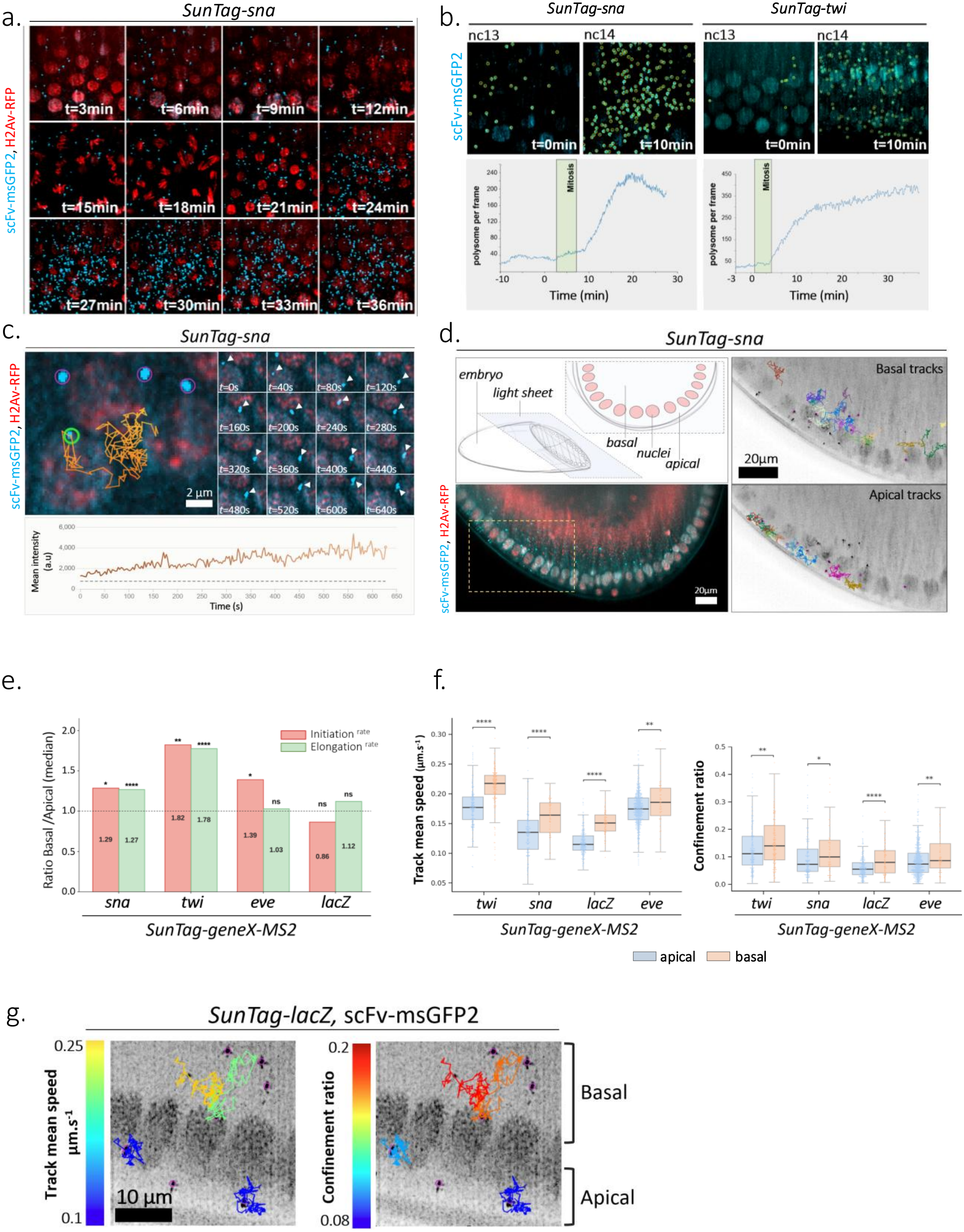
Real-time analysis of translation dynamics during ZGA. (a) Live monitoring of *SunTag-sna* polysomes (blue dots, labelled with scFv–msGFP2) across the mitosis between nc13 and nc14 in an embryo expressing a Histone2Av-mRFP transgene (H2Av-mRFP, red). (b) Number of *SunTag*-*sna* and *SunTag*-*twi* polysomes detected across the mitosis between nc13 and nc14. (c) Representative example of single-particle tracking of *SunTag*-*sna* polysomes (white arrow), and its mean fluorescent intensity over time (bottom panel). (d) Apical and basal tracking of *SunTag-sna* polysomes using lattice light-sheet microscopy in sagittal view, nuclei visualised with H2Av-mRFP (in red) are used to delimit apical and basal compartments. (e) Ratios of translation kinetic parameters between basal and apical tracks. (f) Mean track speed and confinement ratio in the apical and basal compartments. (g) Bottom panels show representative examples of *SunTag-lacZ* tracks with different ranges of speed (left panel) and confinement ratio (right panel).

We next asked whether translation dynamics differed between the apical and basal compartments of the embryo. To address this, we measured two key parameters: the rate at which ribosomes initiate translation on an mRNA and the speed at which they synthesise proteins. We refer to these as translation initiation and elongation rate, respectively. By tracking individual polysomes in three dimensions and analysing fluctuations in their fluorescence intensity over time, we could estimate both parameters for single mRNAs (Fig. 2c,d; see Methods). Our track analysis and translation quantification pipelines are described in detail in^22^. We validated this approach using live and synthetic data and found that trajectories lasting at least 300 seconds provided reliable estimates of translation kinetics (Fig. S2b–d, for complementary details on synthetic data see methods section and^22^). We therefore restricted our analysis to polysomes tracked for at least this duration. Although translation rates varied substantially between individual mRNAs, they remained within a similar range across the four transcripts examined (Fig. S2e,f). For a subset of our reporters, both translation initiation and elongation were faster in the basal compartment than in the apical compartment (Fig. 2e, Fig. S2e,f). These differences were statistically significant for most reporters, consistent with the spatial differences in translational activity observed in fixed embryos (Fig. 1).

We further examined how translating mRNAs move within the embryo (Fig. 2f,g and Fig. S2g,g’). Polysomes in the basal compartment were more mobile and moved faster than those in the apical compartment. Occasionally, we observed polysomes traveling from the basal toward the apical region along nearly straight trajectories (Fig. S2h), suggesting that mRNAs can be transported between compartments while undergoing translation. Although rapid microtubule-mediated apical mRNA transport has been previously established^14,15^, our findings extend this paradigm by demonstrating that polysomes may undergo active, directed transport, as previously reported for centrosome-associated RNAs in cultured cells^23^. Despite these apicobasal differences in polysome dynamics, polysome mobility did not correlate with either translation initiation or elongation rates (Fig. S2i). Together, these findings reveal that translation during ZGA is both spatially organised and heterogeneous, with the basal compartment providing a distinct translational environment that favours faster protein synthesis.

### Ribosomes are differentially distributed across embryo regions

To characterise the ultrastructural organisation of the apical and basal compartments and investigate the spatial distribution of the translation machinery, we optimised a scanning electron microscopy (SEM) workflow for early *Drosophila* embryos. This approach enabled the visualisation of subcellular structures and macromolecular complexes, including organelles, invaginating plasma membranes, and nuclear pores (Fig. 3a and Fig. S3a). The cytoplasm was densely populated with electron-dense particles approximately 30 nm in diameter, consistent with the size of ribosomes^24,25^. However, because our imaging approach provides two-dimensional sections, these particles could represent individual ribosomal subunits, inactive ribosomes, monosomes, or ribosomes assembled into polysomes. Several lines of evidence suggest that a substantial proportion of these particles correspond to translationally engaged ribosomes organised into polysomes. First, electron-dense particles were frequently observed in spiral- or hairpin-like arrangements, characteristic of polysome organisation^25^ (Fig.3b). Second, HHT treatment significantly reduced ribosome occupancy on the endoplasmic reticulum (ER) (Fig. 3c). Third, HHT-induced ribosome run-off resulted in an approximately twofold increase in the number of individual electron-dense particles, suggesting that the identified particles are not fully assembled ribosomes but rather separate large and small ribosomal subunits (Fig. 3d). Together, these observations support the interpretation that many of the electron-dense particles detected by SEM represent ribosomes organised into polysomes under untreated conditions. Nevertheless, because their precise assembly and translational states cannot be unambiguously determined from individual sections, we refer to these particles as ribosomes throughout the following analyses.

**Figure 3:**
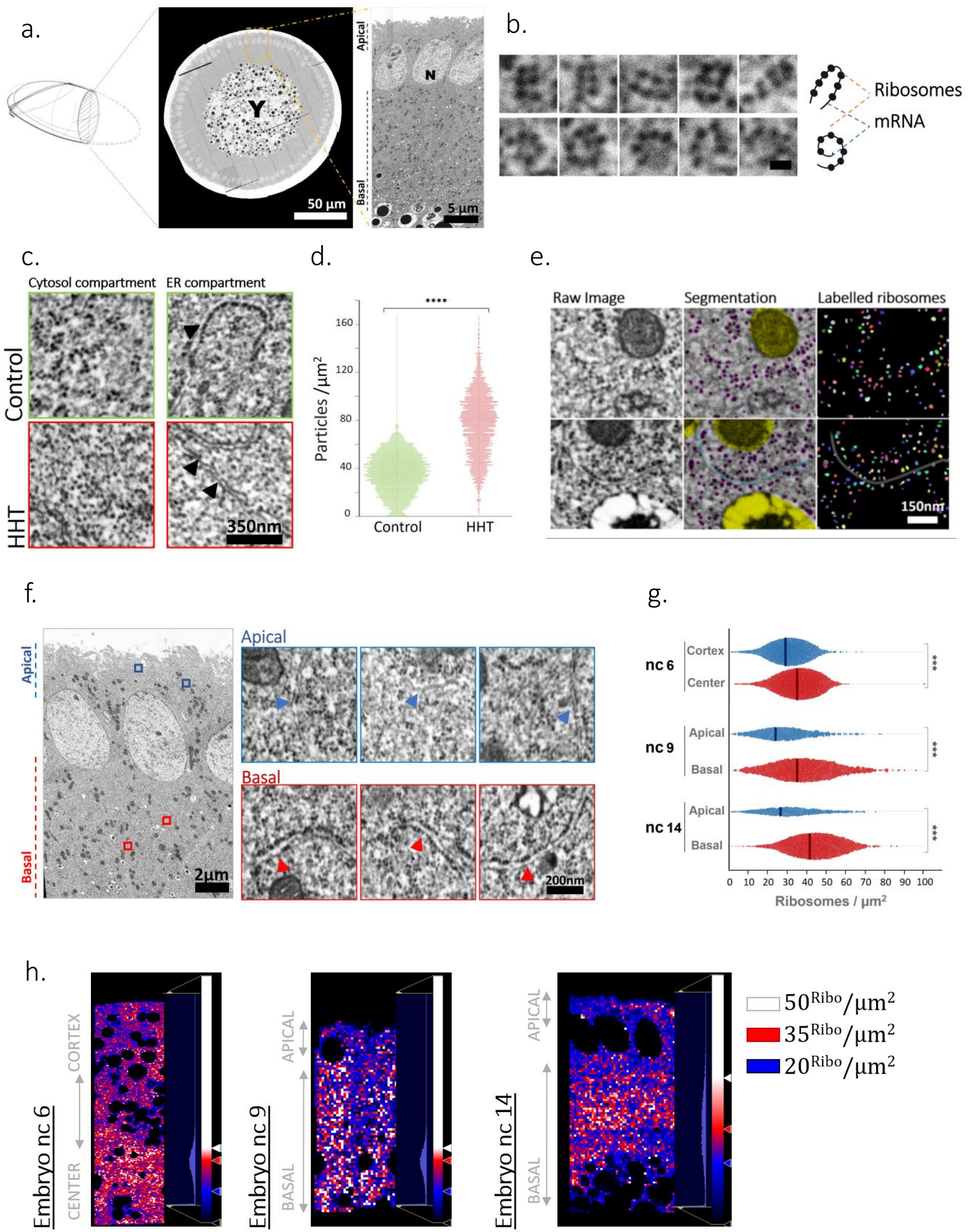
Ribosome distribution is heterogeneous in the early embryo. (a) SEM images of transverse sections of early embryos (Y, yolk; N, nuclei). (b) Representative images of polysomes with spiral and hairpin conformations (scale bar: 60 nm). (c) Representative examples of cytosolic and ER compartments (black arrowheads) in control and HHT-treated embryos. (d) Number of particles segmented under control and HHT-treated conditions (two-sided Mann-Whitney U test, control vs HHT, *** p < 0.0001). (e) Segmentation using EMRibofinder (organelles are shown in yellow; the ER colored in blue middle panel). (f) Representative apical and basal images from a nc14 embryo (ER apical and basal is shown with blue and red arrow heads, respectively). (g) Ribosome density per μm^2^ in the apical and basal compartments (two-sided Mann-Whitney U test, per stage, *** p < 0.0001). (h) Ribosome density maps of transverse sections of nc6, nc9, and nc14 embryos.

To quantitatively characterise the spatial distribution of ribosomes across embryonic compartments, we developed EMRiboFinder, a dedicated image-analysis tool that enables ribosomes detection and density mapping from SEM images (Fig. 3e; see Methods). Using this approach, we generated spatial maps of ribosome density across different stages of embryogenesis. At nc14, coinciding with ZGA, ribosome density was approximately 25% higher in the basal compartment than in the apical compartment (Fig. 3f–h). Beyond this compartment-level difference, ribosomes exhibited a heterogeneous spatial distribution within both regions, revealing local variations in ribosome density. Although ER membranes were present in both compartments, rough ER, studded with ribosomes was markedly enriched in the basal region (Fig. 3f).

We next investigated when spatial heterogeneity in ribosome distribution emerges during embryogenesis. Ribosome enrichment in the basal compartment was already evident at nc9 and could be detected as early as nc6, before nuclear migration to the embryonic cortex (Fig. 3g,h, left panels, and Fig. S3b). Thus, the asymmetric distribution of maternally supplied ribosomes is established early in embryogenesis, preceding both cortical nuclear migration and major ZGA. Together, these findings suggest that the spatial organisation of the maternal ribosome pool prefigures the distinct translational environments observed during ZGA.

### Translation during ZGA relies on a finite pool of maternal ribosomes

Ultrastructural analysis by SEM revealed no morphologically distinct nucleoli at early nc14 (Fig. 3f). A previous study showed that in *Drosophila* early embryos, nucleolus formation is preceded by a precisely timed rDNA transcription^26^. Using FISH probes targeting the internal transcribed spacer 1 (ITS1) of pre-rRNA, we indeed detected accumulation of pre-rRNA at the onset of major ZGA (Fig. S4a). However, the onset of rRNA transcription does not necessarily coincide with the availability of functional ribosomes in the cytoplasm, given the time required for rRNA processing, ribosomal subunit assembly and nuclear export^27^. Consistent with a limited contribution of newly synthesised ribosomes during ZGA, quantitative analysis of our EM maps revealed only a modest increase (∼9.5%) in ribosomal particle density between nc6–9 and nc14 (Fig. S3c). Thus, the extensive remodelling of the embryonic transcriptome during ZGA is not accompanied by a substantial increase in ribosome density. Together, these observations suggest that translation during ZGA relies predominantly on a pre-existing and finite pool of maternally supplied ribosomes.

### ZGA is accompanied by a progressive decline in translational activity

The relatively stable ribosome density during ZGA raises the possibility that ribosome availability becomes limiting as translational demand increases. During this transition, the size of the embryonic mRNA pool is determined by the balance between zygotic transcription and maternal mRNA clearance^5,6,28^. If zygotic transcript accumulation outpaces maternal mRNA degradation, the resulting increase in mRNA abundance could exacerbate competition for a finite pool of maternal ribosomes.

To investigate whether zygotic transcription generates a translational demand that exceeds the capacity of the maternal ribosome pool, we quantified translation at single-mRNA resolution across successive stages of nc14. Using our *SunTag* reporters, we monitored polysome fluorescence intensities at early, mid-, and late nc14 (Fig. 4a and Fig. S4b).

**Figure 4:**
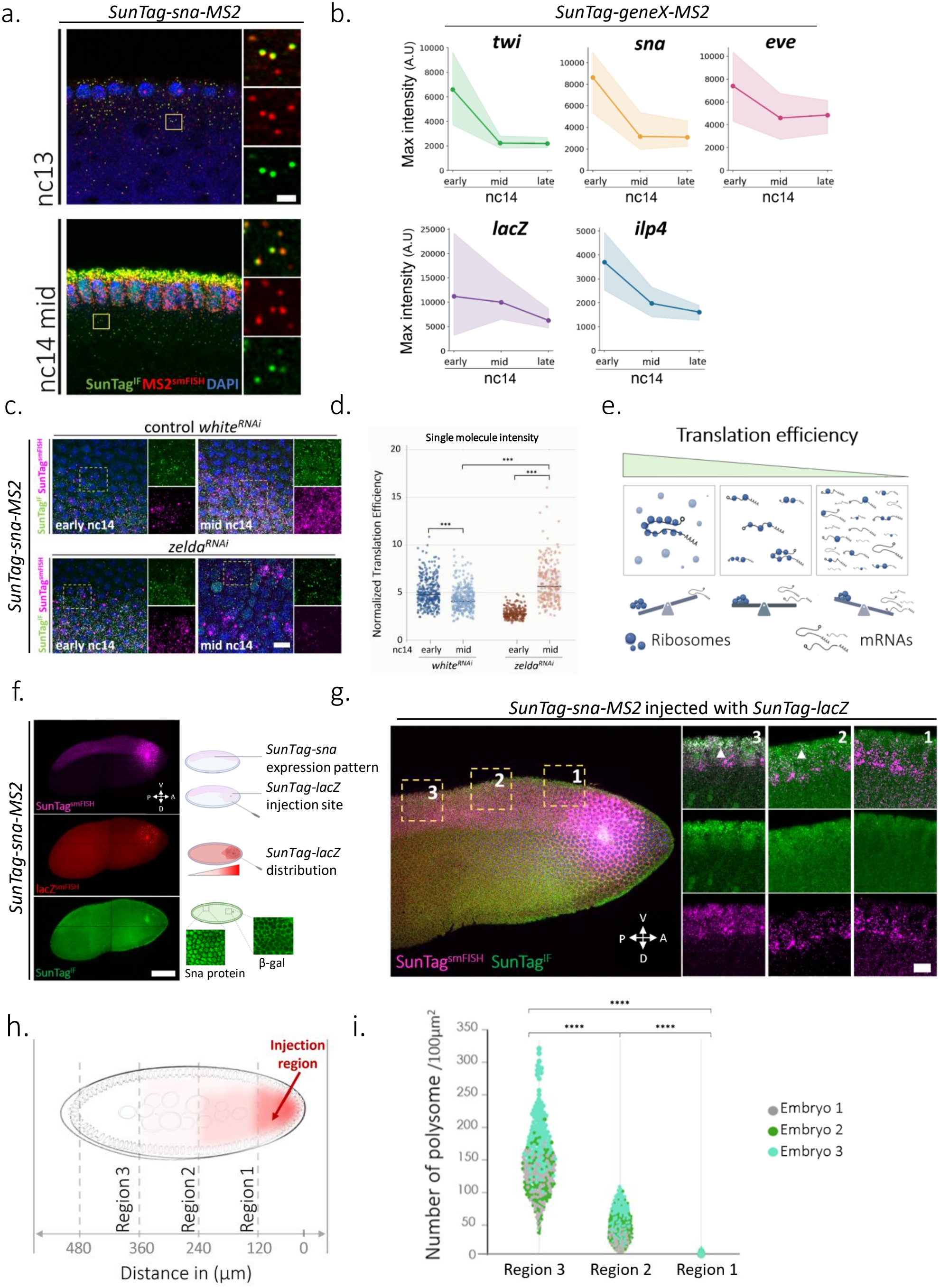
Translation efficiency changes during ZGA. (a) nc14 Immuno-smFISH with GCN4 antibody and MS2 probes in nc13 or nc14 embryos expressing the *SunTag-sna* transgene (scale bar: 2,5 μm). (b) Changes in the maximum SunTag IF intensity of individual polysomes during early, mid, and late nc14. (c-d) Quantification of *SunTag-sna* polysome intensities in embryos subjected to *zelda*^*RNAi*^ or *white*^*RNAi*^ during early and mid nc14. Differences were assessed using a two-sided Mann-Whitney U test ***p<0.001 (scale bar: 20 μm). (e) Illustration of the mRNA/ribosome balance. As mRNA abundance rises relative to a fixed ribosome pool, fewer ribosomes engage each transcript and translation efficiency decreases. (f) *SunTag-lacZ* mRNA was injected into embryos expressing the *SunTag*-*sna* transgene. SunTag IF and smFISH were performed 30 min after injection. Left: representative images showing SunTag smFISH and SunTag IF detection of *SunTag*-*sna* and *SunTag-lacZ*. Right: schematic representation of the endogenous *sna* expression pattern and the *SunTag*-*lacZ* mRNA injected region (A, anterior; P, posterior; V, ventral; D, dorsal; scale bar: 100 μm). (g, h) Injected embryos were subdivided into three regions according to their distance from the injection site: proximal (1), intermediate (2), and distal (3) (scale bar: 10 μm). (i) Polysome numbers were quantified in each region in 100μm^2^ areas (n = 305, 365 and 314 areas in region 1, 2 and 3 respectively, (100 µm^2^ each) using Mann-Whitney U test with Bonferroni correction *\*\*\*\**p < 0.0001).

Because the transcripts analysed became highly concentrated in the apical compartment during nc14, limiting reliable segmentation and single-molecule quantification, we restricted this temporal analysis to the basal compartment to minimise biases associated with molecular crowding.

Strikingly, all 5 *SunTag* reporters exhibited a significant and progressive decrease in translation-site fluorescence intensity during nc14, with reductions ranging from 65% to 46% between early and late stages (Fig. 4b). In contrast, the MS2 fluorescence intensity associated with polysome remained largely unchanged (Fig. S4c,d), indicating that the decrease in SunTag signal was not accompanied by a comparable change in the detected mRNA signal. A similar decline in translation was reported by an independent group for a *SunTag-hb* reporter^29^. Together, these measurements reveal a progressive reduction in the efficiency of translation, namely the number of ribosomes loaded per mRNA during ZGA. These findings indicate that translation of the zygotic transcripts examined becomes progressively attenuated during nc14, consistent with the possibility that increasing translational demand places constraints on the finite pool of maternally supplied ribosomes.

### Inhibition of zygotic transcription alleviates the decline in translation during ZGA

To test whether the progressive decline in translational activity during ZGA reflects increasing competition for a finite pool of maternal ribosomes, we perturbed zygotic transcription by maternally depleting Zelda, a pioneer transcription factor required for widespread activation of the zygotic genome^30-32^. Zelda also promotes maternal mRNA clearance through the transcriptional activation of zygotic microRNAs, including the miR-309 cluster^32,33^. Zelda depletion is therefore expected to have opposing effects on translational demand, reducing the production of zygotic mRNAs while promoting the persistence of a subset of maternal transcripts.

We quantified translation at single-mRNA resolution in Zelda-depleted and control (*white* ^RNAi^) embryos. Whereas *SunTag*-*sna* polysomes fluorescence progressively declined throughout nc14 in control embryos, this decline was abolished upon Zelda depletion (Fig. 4c,d). By mid-nc14, translation sites exhibited higher fluorescence intensities in Zelda-depleted embryos than in controls, indicating increased ribosome occupancy on individual mRNAs. Conversely, polysome intensities were lower in Zelda-depleted embryos at early nc14 (Fig. 4c,d). This effect may reflect the changing balance between the effects of Zelda depletion on zygotic mRNA production and maternal mRNA clearance.

Although the simultaneous perturbation of zygotic transcription and maternal mRNA clearance precludes directly attributing these changes to reduced competition for ribosomes, the increased translation-site intensity observed upon Zelda depletion at mid-nc14 reveals that translation in control embryos operates below its maximal achievable capacity, at least for the *SunTag-sna* reporter. Indeed, perturbing the dynamics of the embryonic mRNA pool is sufficient to enhance ribosome occupancy on individual translating mRNAs, suggesting that translational activity is constrained under physiological conditions. Together, these findings support a model in which the dynamic remodelling of the embryonic transcriptome during ZGA influences the allocation of a finite pool of maternal ribosomes, potentially contributing to the progressive attenuation of translation during nc14.

### A rapid increase in mRNA abundance saturates translation

To test whether an acute increase in mRNA abundance is sufficient to constrain translation dynamics, we sought to alter the ribosome-to-mRNA ratio in the opposite direction to that induced by Zelda depletion. We generated an in vitro-transcribed, capped, and polyadenylated *SunTag-lacZ* reporter mRNA and injected it into embryos expressing the *SunTag*-*sna* transgene. This strategy allowed us to simultaneously monitor translation of the exogenous *SunTag-lacZ* reporter and assess how a sudden increase in transcript abundance affects translation of an endogenous mRNA (*SunTag-sna*). We injected approximately 2 ng of reporter mRNA, corresponding to the estimated total mRNA content of a late-nc14 embryo^34^, thereby approximately doubling the transcript pool without increasing the available maternal ribosome population. We first confirmed the production of both SunTag-tagged proteins, with beta-galactosidase (β-gal) accumulating in the cytoplasm and Sna localising to the nucleus (Fig. 4f, bottom panel). Although injected *SunTag-lacZ* transcripts were detected throughout the embryo, their distribution remained strongly biased toward the injection site, even 30 min after injection (Fig. 4f, top panel). We therefore took advantage of this spatial gradient to assess the effect of increasing mRNA abundance on translation as a function of local transcript concentration. To this end, we divided the embryo into three regions along the injection gradient, with region 1 closest to the injection site and regions 2 and 3 progressively farther away (Fig. 4g,h). Strikingly, although actively translating *SunTag-sna* polysomes were readily detected in regions distant from the injection site, their abundance was markedly reduced in the vicinity of the injection site, where exogenous *SunTag-lacZ* transcripts were highly concentrated (Fig. 4i). Consistent with this local reduction in translation, nuclei near the injection site exhibited approximately twofold lower levels of mature Snail protein than those located farther away (Fig. S4e-g). Moreover, *SunTag-sna* polysomes remained detectable in the mesoderm following injection of non-coding *lacZ* (*nclacZ*) mRNA (Fig. S4h–i). Together, these findings indicate that an acute, local excess of exogenous coding mRNA (*lacZ*) is sufficient to impair endogenous *sna* translation and reduce nuclear Snail protein accumulation within 30 min.

To further characterise the dynamics of this translational response, we repeated the mRNA injection experiments and fixed embryos 10 min after injection. At this earlier time point, *SunTag-sna* polysomes remained detectable near the injection site, but their abundance progressively decreased with increasing local concentrations of competing *SunTag-lacZ* transcripts (Fig. S4j), consistent with our observations at 30 min post-injection. Notably, this analysis revealed a more rapid depletion of translating polysomes in the basal compartment than in the apical compartment (Fig. S4h right panel). This spatial difference may reflect the combined effects of higher *SunTag-sna* mRNA abundance in the apical compartment and greater accessibility of the basal cytoplasm to the injected transcripts, which can diffuse more freely through the syncytial embryo. Together, these findings demonstrate that a sudden increase in mRNA rapidly impairs the translation of competing transcripts in a spatially dependent manner. They support a model in which an excess of transcripts relative to the available translation machinery leads to its local saturation.

## Discussion

How cells allocate translational resources in space and time to meet changing demands for protein synthesis remains a fundamental question in gene expression regulation. Using single-molecule imaging in the early *Drosophila* embryo, we uncover three interconnected features of translational regulation: (i) spatial heterogeneity in translational efficiency and kinetics, (ii) constraints associated with a finite and spatially heterogeneous pool of maternally supplied ribosomes, and (iii) sensitivity of translational activity to the balance between mRNA abundance and ribosome availability. Together, these findings support a model in which the expanding pool of zygotic transcripts competes for a limited supply of maternal ribosomes, thereby linking translational activity to both the spatial organisation of the cytoplasm and the evolving demands of the embryonic transcriptome. Our study thus highlights ribosome availability as an additional dimension of translational regulation, acting alongside transcript-specific regulatory mechanisms to shape protein synthesis during development.

Our findings uncover substantial subcellular heterogeneity in translational efficiency and kinetics, demonstrating that identical mRNAs can exhibit distinct translational behaviours depending on their position within the embryonic cytoplasm. This basal translational advantage, observed irrespective of intrinsic mRNA localisation preferences, may be partly explained by the asymmetric distribution of ribosomes and rough ER. Spatial differences in the abundance or activity of translation initiation and elongation factors could also contribute to this heterogeneity, although current technical limitations prevent us from assessing their relative contributions. Our findings establish subcellular position as a determinant of translational activity, revealing how the spatial organisation of the translational machinery can adjust protein synthesis independently of transcript sequence identity.

Beyond this spatial organisation, single-molecule measurements uncovered a progressive decline in translation coincident with the surge of zygotic transcription. Perturbing mRNA abundance was sufficient to modulate this decline, supporting a model in which the expanding transcriptome places increasing demands on a finite pool of maternally supplied ribosomes. In this framework, ZGA not only introduces new transcripts but also changes the translational environment experienced by pre-existing mRNAs. Ribosome availability may thus constitute a shared constraint that couples the translation of individual transcripts to the global composition of the transcriptome. Importantly, this constraint is unlikely to operate uniformly across the embryo. The basal enrichment of ribosomes may locally alleviate competition, whereas regions with lower ribosome density may be more sensitive to increases in transcript abundance. Spatial organisation and ribosome limitation would therefore represent two interconnected dimensions of translational regulation, allowing identical mRNAs to experience different translational outputs depending on both their subcellular position and the developmental state of the embryo.

Competition for a limited ribosome pool also provides a potential mechanism for translational selectivity during ZGA. As transcript abundance increases, mRNAs may differ in their ability to maintain ribosome recruitment, according to their initiation efficiency, regulatory features, or access to ribosome-rich territories. This mechanism could act alongside developmentally regulated cytoplasmic polyadenylation, previously implicated in translational prioritisation during early embryogenesis in flies, zebrafish, and mice^6,35^. Rather than relying exclusively on transcript cis-regulatory features, the embryonic translatome may therefore emerge from the interplay between mRNA-specific properties and the availability of shared translational resources. This limitation may be transient and alleviated at later developmental stages as zygotic ribosome biogenesis and export replenish the pool of translationally competent ribosomes. Alternatively, the reactivation of dormant ribosomes could contribute to this process^36^, although the existence of such ribosomes in *Drosophila* remains to be demonstrated.

More broadly, our findings suggest that the translational output of a gene cannot be considered independently of the cellular transcriptome and the resources available to translate it. A finite ribosome pool introduces an intrinsic coupling between mRNAs, whereby an increase in the abundance of one transcript population can influence the protein production of others. Such resource-dependent regulation may be particularly relevant during rapid changes in gene expression, including proliferative growth, tissue regeneration, oncogenic transcriptional amplification, or viral infection, when large amounts of newly produced RNA compete for a shared translational machinery. By linking transcriptome expansion to spatially heterogeneous translational capacity, our work identifies ribosome availability as a potential organising principle of gene expression during developmental transitions.

## Materials and Methods

### Fly lines and genetics

All crosses were kept at 25°C, with a 12h light/dark cycle. Flies were raised on medium containing (per liter): 8.75g of agar, 75g of dry yeast, 75g of corn flour and 49.5mL of Moldex (diluted in absolute ethanol). *SunTag-twi* flies were generated in ^12^. The five others *SunTag* transgenic lines (*sna, eve, Kr, lacZ*) were generated in this study. For live imaging, *nos-scFv-msGFP2*^21^ and His2Av-mRFP (Bl23651) were used. For the inhibition of zygotic transcription, *zelda*^*shRNA*^/*nos-gal4* females were generated by crossing *zelda*^*shRNA*^ (generated in ^37^) with *nos-gal4* (BDSC: 4937) flies. *white*^*RNAi*^ (BDSC: 35573) flies were used as control. Virgin females were crossed with *SunTag-sna* males (this study) and kept in cages for embryo collection.

### Embryo fixation

Embryo Fixation was carried out according the protocol described in detail in^21, 38^. In short, 0–4 h embryos were dechorionated with bleach for 3 min, rinsed with water and fixed 1:1 heptane:formaldehyde-10% for 25 min on agitation. After fixation embryos were washed in methanol 3 times and stored at - 20°C.

### smFISH and IF in early embryos

For exhaustive protocol please see ^21,38^. Embryos were sequentially washed in 1:1 ethanol for 5 min, followed by two brief rinses and two 5-min washes in 100% ethanol. After a brief rinse and a 5-min wash in 100% methanol, embryos were rinsed twice in PBST-RNAsin and washed four times for 15 min in PBST-RNAsin supplemented with 0.5% BSA. Embryos were then incubated in wash buffer for 20 min. Hybridization buffer containing fluorescently labelled probes was added to the embryos, and samples were incubated overnight at 37°C in the dark. Following hybridization, embryos were washed twice in prewarmed wash buffer at 37°C, then incubated for 45 min at 37°C in wash buffer supplemented with 0.5% BSA and an Alexa Fluor 555-conjugated anti-mouse secondary antibody (1:500). DAPI was subsequently added (1:1,000) and samples were incubated for 15 min at 37°C. Embryos were washed three times in 2× SSC containing 0.1% Tween-20 and mounted in ProLong Diamond antifade reagent. Samples were spread onto microscope slides, plated on coverslip, and dried for at least 24 h in the dark. Slides were imaged directly or stored at 4°C until imaging.

### HHT treatment and fixation for embryo

Dechorionated embryos were incubated in 1:1 heptane 20mM Hepes pH 7.4 containing 100ug/ml HHT for 20min on agitation. Embryos were then transferred into a 2ml tube and fixed as described above.

### Confocal microscopy and image acquisition

smFISH-IF samples were imaged using an inverted Zeiss LSM 880 confocal microscope equipped with a fast Airyscan detector and a 405-nm diode laser and an argon laser providing 458-, 488-, and 514-nm excitation lines. Images were acquired using a 40× Plan-Apochromat oil-immersion objective (NA 1.4), with approximately 40 µL of immersion oil applied before each acquisition. Laser power was checked and adjusted, and the Airyscan detector was calibrated as described in the live-imaging protocol. Embryos were selected according to developmental stage based on DAPI fluorescence and nuclear shapes.

### Image analysis with SmFisher 4.1

RNA single-molecule quantification was performed using a custom software SmFisher 4. Individual RNA spots were identified using a difference of Gaussian filter with a manually adjusted detection threshold. We classified the detected objects in transcription sites and single molecules thanks to an unsupervised classifier and we eventually perform some manual corrections on the results to quantify only single molecule signals. For each molecule segmented, the software provides the following parameters: mean fluorescence intensity, standard deviation of fluorescence intensity, upper intensity bound, mean and total intensity normalised to background, and mean maximum intensity with and without background normalisation (software availability: SmFisher).

### Benchmarking smFISHer for single molecule quantification

We tested the limit of the single molecule analysis in fixed sample with SmFisher 4.1. We first validated the absence of non-specific dots that could be counted as polysome in IF with the GCN4 antibody. To do so, we control for the absence of dots outside of *sna* expression pattern Supplementary Fig. 1b). We observed that single-molecule measurements with SmFisher 4.1 were highly sensitive to molecular concentration (Supplementary Fig. 1c), potentially because molecular crowding promotes clustering and increases background signals, both of which are difficult to control or normalise. To investigate this effect, we performed measurements using fluorescent 90 nm beads (SPHERO™ Fluorescent Beads) at different concentrations. All tested parameters showed concentration-dependent biases, particularly at intermediate and high bead concentrations.

However, maximum intensity was less sensitive to bead density at low and intermediate concentrations. We therefore selected maximum intensity as the metric for smFISH-IF analysis, while ensuring that measurements were performed within a concentration range in which molecular density did not significantly affect the readout. Finally, we validated that colocalization precision was comparable between the apical and basal compartments by comparing the colocalisation percentages obtained for SunTag FISH, MS2 FISH, and SunTag IF (Supplementary Fig. 1d,e). The maximum achievable colocalisation precision was assessed by measuring the colocalisation of two immunofluorescence signals targeting the SunTag repeats, using a mouse primary antibody detected with a 566-conjugated secondary antibody and a rabbit primary antibody detected with a 488-conjugated secondary antibody (Supplementary Fig. 1e,f).

### Statistical analysis of single-molecule mRNA and translation signals in fixed embryos

To analyse differences in the apico-basal intensity distribution of the FISH-IF signals for each SunTag–mRNAs, we analysed from 4–6 nc14 embryos per construct. The numbers of apical and basal paitricles (a/b), were: *SunTag-sna* (n = 2,028/1,979), *SunTag-eve* (n = 1,006/678), *SunTag-lacZ* (n = 1,223/1,118), *SunTag-twi* (n = 2,970/2,822), *SunTag-Kr* (n = 1,442/1,496), and *SunTag-ilp4* (n = 1,269/1,399). Apical and basal signal intensities were compared separately for each gene using two-sided Mann–Whitney U tests, with Bonferroni correction for six comparisons per signal. To compare SunTag FISH and mRNA FISH signal intensities across nc14 developmental stages (early, mid and late), we analysed 3–7 embryos per construct and stage. The numbers of measurements for each stage were as follows: *SunTag-sna* (early: n = 2,220; mid: n = 3,230; late: n = 6,784), *SunTag-twi* (early: n = 4,013; mid: n = 4,808; late: n = 10,478), *SunTag-eve* (early: n = 380; mid: n = 771; late: n = 1,177), *SunTag-ilp4* (early: n = 2,621; mid: n = 2,998; late: n = 3,675), and *SunTag-lacZ* (early: n = 1,356; mid: n = 2,322; late: n = 8,172).

## Real time imaging of translation

### Fly cross and embryo preparation

Approximately 20 virgin females expressing the fluorescent-free SunTag detector scFv-msGFP2 and H2A-mRFP, were collected from amplification bottles over 1–2 days. Active dry yeast was rehydrated to form a thick paste, and approximately half a teaspoon was spread onto a 35-mm apple juice agar plate. The plate was used as the base of a population cage containing the females and approximately 10 males carrying the SunTag/MS2-tagged gene of interest. Cages were maintained at 25°C under a day–night light cycle. Apple juice plates supplemented with fresh yeast paste were replaced daily for at least 3 days before embryo collection for imaging.

### Mounting for lattice light sheet

A mounting device was assembled using a 4 cm^2^ piece of breathable Biofoil membrane secured within a membrane holder and frame, with the hydrophobic side facing upwards, for more details see^38^. Approximately 100 µL of heptane glue was applied to the membrane surface and allowed to dry for several minutes. To collect embryos at specific developmental stages, apple juice plates supplemented with fresh yeast paste were replaced in the morning. To enrich for early embryos nc12–13, embryos were collected 3 h after plate replacement. Approximately 20 embryos were transferred onto double-sided tape attached to a microscope slide using a clean paintbrush. The embryos were dechorionated by gently rolling them with a spoon-shaped piece of folded double-sided tape. Successful dechorionation was assessed by the glossy and transparent appearance of the embryos. This step was performed rapidly to minimize dehydration. Dechorionated embryos were transferred individually onto the Biofoil membrane and oriented by gently rolling them with the tape tool to facilitate imaging of the ventral side, which is slightly concave. A coverslip was then placed over the embryos with approximately 100 µL of 10× oil applied to its surface. The four corners of the coverslip were gently pressed to ensure stable contact with the mounting device. Excess oil was removed from the coverslip edges using a tissue and 70% ethanol. The mounted embryos were then ready for imaging.

### Live imaging with lattice light sheet microscope

Live embryo movies were acquired using a Lattice LightSheet 7 microscope (Zeiss LLS7) equipped with excitation and detection objectives equivalent to 13.3×/0.4 NA and 44.8×/1.0 NA, respectively. Embryos expressing *scFv-msGFP2, His2av-mRFP*, and the specific SunTag transgene were imaged using a 488-nm laser with a 20-ms exposure time and a 561-nm laser with a 10-ms exposure time. For each time point, 30 z-slices were acquired at 0.1-µm intervals, corresponding to a total axial range of 3 µm. Images were acquired at 3-s intervals, and movies typically lasted 20– 40 min.

### Single particle tracking

Movies were processed using ZEN Blue software (version 2.3 Lite; Zeiss) with a deconvolution factor at 0.7, followed by simple de-skewing and orthogonal projection. Photobleaching correction was performed in Fiji using an exponential fit. Particle tracking was performed using the TrackMate plugin in ImageJ. Tracks were generated using the Simple LAP tracker with a linking maximum distance of 2 µm, a gap-closing maximum distance of 2 µm, and a maximum frame gap of 3 frames. Only tracks lasting longer than 300 s were retained for subsequent analysis. Motion parameters such as particle speed, confinement ratio and linearity of forward progression were available in the track stat output from TrackMate.

### Translation kinetic analysis

Tracks selected for analysis had a minimum length of 300s, frame interval=3s. The kinetics of translation were estimated from the fluorescence intensity of individual polysome, using the autocorrelation-based approach implemented in HOT-POT application and described in detail in^22^. For each track, the autocorrelation function was computed using a multiple-tau algorithm and fitted with the appropriate analytical expression, accounting for the ratio of the SunTag sequence length to the total ORF length, to estimate the translation elongation and initiation rates. In this study, all reporters contain 32 SunTag repeats (790 AA), followed by different protein lengths (Eve= 330 AA, Twist= 407 AA, Snail= 390 AA, LacZ 1047AA). The G_PoI(\tau) equation, which accounts for an ORF/tag ratio below 1, was used to estimate the translation kinetics parameters of *eve, sna*, and *twi*. In contrast, *lacZ* translation kinetics were analyzed using the G_sl(\tau) equation corresponding to an ORF/tag ratio above 1.

### Synthetic data analysis

We incorporated synthetic data into our analysis pipeline to validate it. For given values of the translation elongation rate and initiation rate, we generated artificial tracks with lengths T ranging from 50 to 5,000 s and sampling intervals dt ranging from 0.1 to 60 s. For each combination of (T, dt), we estimated initiation and elongation rates and calculated the relative error with respect to the known ground-truth values. For a given dt, both parameters were recovered within the same order of magnitude of the true values above a specific track length T.

### Access to HOTPOT track analysis application

We developed this tool to facilitate the handling and analysis of live polysome imaging data. The application allows users to test and select the most suitable model for measuring translation kinetic parameters, as it provides access to several equations for estimating the kinetics of translation. In addition, it includes tools to generate, analyse and plot customized synthetic data. This application is available through the docker repository HOTPOTKineticApp.

## Scanning electron microscope

### Embryo fixation

Embryos were dechorionated with bleach for 3 min. Embryos were briefly washed in a permeabilisation cocktail consisting of 9 mL limonene, 500 µL cocamide, and 500 mg saponin. They were then fixed for 25 min at room temperature under agitation on a rotary shaker in a solution containing 500 µL heptane, 125 µL paraformaldehyde (PFA), 40 µL glutaraldehyde, and 335 µL PBS, resulting in final concentrations of 4% PFA and 2% glutaraldehyde. Following fixation, embryos were washed in PBS supplemented with 0.1% Triton X-100 and subsequently resuspended in PFA-glutaraldehyde solution in PBS.

### Embryo preparation and image acquisition

Embedding in resin was carried out using a Pelco Biowave PRO+ Microwave processing system (Ted Pella). The details of the program are listed in the supplementary table 1. Briefly, the embryos were post-fixed with 2% osmium in cacodylate buffer 0.1 M pH7.4, washed with distilled water and incubated in 2% uranyl acetate overnight at 4°C. The next day, the samples in uranyl acetate were heated 10 min at 37°C and processed with the Biowave (without washing). After processing, the samples were washed with distilled water, and dehydrated in growing concentrations of acetonitrile (50/70/80/90/100/100/100%). Finally, embryos were progressively impregnated in EPON 812 hard resin, placed on a sheet of ACLAR to form a thin resin film and polymerized at 60°C for 48h. The selected embryos were then cut out and mounted on an empty resin block to enable transverse sectioning. 70 nm-thin sections were prepared using a Leica UCT or a Leica UC Enuity Ultramicrotome with a Diatome Ultra 35° diamond knife. Sections were collected on silicon chips and imaged using a scanning electron microscope Gemini 360 Zeiss equipped with a Volume BSD electron detector at the MRI EM4bio facility. Large mosaics were acquired in representative regions using Atlas 5 software. The acquisition parameters were: high vacuum mode, EHT: 1.5 kV; aperture: 30 µm; working distance 4 mm; pixel size: 1 nm; dwell time: 6.4µs. All chemicals were obtained from Electron Microscopy Sciences. To facilitate image visualisation and interpretation, the grayscale contrast of SEM-BSE images was inverted to mimic the conventional appearance of TEM micrographs. All chemicals were obtained from Electron Microscopy Sciences.

### SEM image analysis with EMRiboFinder

To enable automated detection and quantification of individual ribosomes in electron microscopy images, we developed EMRiboFinder, a custom Python-based image analysis pipeline combining machine learning-assisted pixel classification, watershed-based object segmentation, and automated exclusion of non-ribosomal structures (software availability: [EMRiboFinder](https://src.koda.cnrs.fr/antonio.trullo/emribofinder.git)).

First, raw electron microscopy images were processed using a supervised pixel classifier implemented in ilastik^39^ (version 1.4.0). The classifier was specifically trained on representative images to distinguish ribosome-associated electron-dense signals from the surrounding background. The resulting segmentation masks were subsequently processed using a watershed algorithm to separate adjacent signals and identify individual, approximately spherical objects corresponding to putative ribosomes. To improve detection specificity, candidate objects were subjected to a size-based filtering step, excluding structures below a predefined threshold established according to the expected dimensions of eukaryotic ribosomes (approximately 25–30 nm in diameter). We trained a dedicated Cellpose neural network^40^ (version 3.1.0) to segment larger subcellular compartments and organelles, including nuclei and mitochondria. The resulting segmentation masks were then used to exclude candidate detections overlapping with these compartments, thereby eliminating signals unlikely to correspond to ribosomes.

This sequential segmentation and filtering strategy enabled the automated identification of ribosome-sized particles while reducing interference from surrounding cellular structures, providing a framework for the quantitative analysis of ribosome abundance and spatial distribution within the embryonic cytoplasm.

## Injecting mRNA and IF - smFISH

### In vitro mRNA transcription

The *SunTag-lacZ-MS2* cassette was amplified from the parental plasmid using a primer pair (Forward CCGAGCTCGGATCCGCCACCTAATACGACTCACTATAGGGAGACCGCTCTATACTCGATCCCG, Reverse CTACGCAATAGTGATGGTGC) in which the forward primer carried a 5′ overhang encoding the T7 promoter. PCR products were gel-purified, and 0.3 µg of template was used per T7 reaction. The non coding *nclacZ* mRNA was in-vitro transcribed from a DNA template (synthesized by Twist Bioscience©) with the T7 promoter, *eve* 5’and 3’UTRs analogously to the coding *SunTag-lacZ*. All start codons have been removed during the design of the DNA template (sequences available on demand). Both coding and non-coding *lacZ* mRNAs were transcribed in vitro, capped, and polyadenylated using the HiScribe® T7 ARCA mRNA Kit (with tailing; NEB #E2060S). mRNA was purified by phenol/chloroform extraction, followed by ethanol precipitation, resuspended in ultrapure water, dosed with nanodrop and stored at −20 °C until use.

### mRNA injection

Embryos were dechorionated using adhesive tape, as described for live microscopy, and aligned on coverslips coated with heptane glue. The embryos were desiccated for 3 min at room temperature in a large Petri dish containing silica gel and then covered with Voltalef Oil 10S (VWR). mRNAs resuspended in ultrapure water were injected using Femtotips® I needles (Eppendorf) connected to a FemtoJet microinjector (Eppendorf). Typically, 2 to 2h30 post fertilization embryos were injected per experiment at room temperature. Following injection, embryos were incubated at 25°C for 10–30 min. 2 ng of purified RNAs (coding and non-coding *lacZ*) were injected into embryos. To detach and resuspend the embryos from the heptane-glue-coated coverslip, the coverslip was immersed into 2 mL of heptane in a glass vial and briefly vortexed. The coverslip was then removed, and as much heptane as possible was aspirated using a P1000 pipette. A 1:1 mixture of heptane and formaldehyde was added, and the sample was agitated for 25 min to fix the injected embryos. Subsequent fixation steps were performed as described in the Embryo Fixation section. Embryos were stored at −20°C until further analysis. SmFISH and SunTag immunofluorescence (IF) on injected embryos were performed in Corning™ PYREX™ spot plates, following the protocol described above in the SmFISH and IF section. Notably, although similar amounts of coding and non-coding *lacZ* mRNA were injected per embryo, the non-coding version exhibited a greater degree of diffusion than its coding counterpart.

## Acknowledgements

We thank Frank Martin, Florence Besse, and Jean-Yves Roignant for scientific discussions and for their careful reading of the manuscript. We thank Mai Nguyen Chi (Laboratory of Pathogens and Host Immunity, Montpellier, France) and her group for their support with the injection experiments, and Florence Agbazahou for her work in molecular biology. We also thank Christine Rushlow for providing the *UAS-shRNA-zld* fly line. We acknowledge the imaging facility MRI, member of the national infrastructure France-BioImaging supported by the French National Research Agency through the France 2030 project FBI BIOGEN (France-BioImaging) with Sylvain De Rossi and Virginie Georget for their excellent assistance with lattice light-sheet microscopy. We acknowledge the Biocampus Drosophila facility of Montpellier.

## Author contributions

Conceptualization: M.L. P.B; Data curation: P.B., C.C., L.B., M.V., A.W.; Formal analysis: A.T., S.T, T.E.S.; Funding acquisition: M.L., P.B, T.E.S; Investigation: P.B., C.C., L.B., M.V., A.W, S.T, T.E.S, M.L; Methodology: A.T., S.T, P.B, L.B; Project administration: M.L., T.E.S.; Software: A.T., S.T.; Supervision: M.L.,T.E.S; Validation: P.B., S.T, C.C., L.B., M.V., A.W., A.T, T.E.S, M.L.; Visualization: P.B., A.W., C.C. S.T.; Writing original draft: M.L., P.B. Writing – review & editing: P.B., C.C., S.T, L.B., M.V., A.W., A.T, T.E.S and M.L.

---

**Figure S1:**
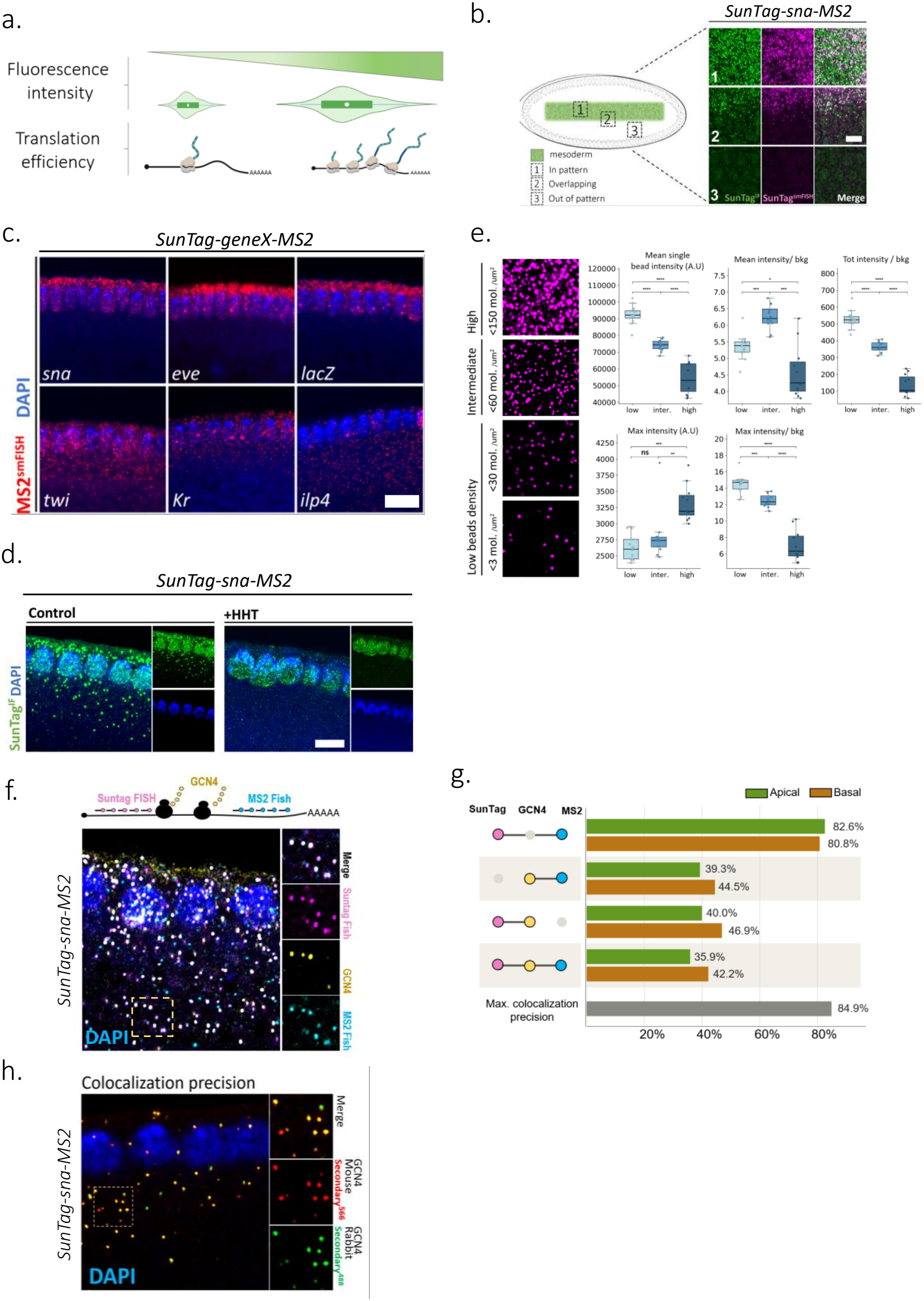
Single-molecule translation efficiency quantification. (a) SunTag IF signal intensity per mRNA molecule reflects the number of ribosomes engaged in translation and thus serves as a proxy for translation efficiency. (b) SunTag IF signal inside and outside the *sna* mRNA expression pattern (scale bar: 20 μm). (c) Representative confocal images of late nc14 embryos expressing MS2-tagged transgenes, detected by smFISH using *MS2* probes, illustrating distinct subcellular mRNA localization patterns (scale bar: 20 μm). (d) SunTag IF in control and HHT-treated embryos showing polysomes and nuclear proteins (scale bar: 10 μm; contrast adjusted to nuclear signal brightness). (e) Analysis of different fluorescence parameters of 90-nm TetraSpeck beads at different concentrations. (f) Dual 5’ and 3’ smFISH labelling with *SunTag* (pink) and *MS2* (cyan) probes and with GCN4 antibody (SunTag IF) (yellow). (g) Percentage of colocalisation measured with the different combinations of SunTag/MS2 smFISH signals; GCN4/MS2 or GCN4/SunTag smFISH signals. (h) Colocalisation precision was estimated by detecting the SunTag repeats simultaneously with mouse (566-conjugated secondary) and rabbit (488-conjugated secondary) primary antibodies.

**Figure S2:**
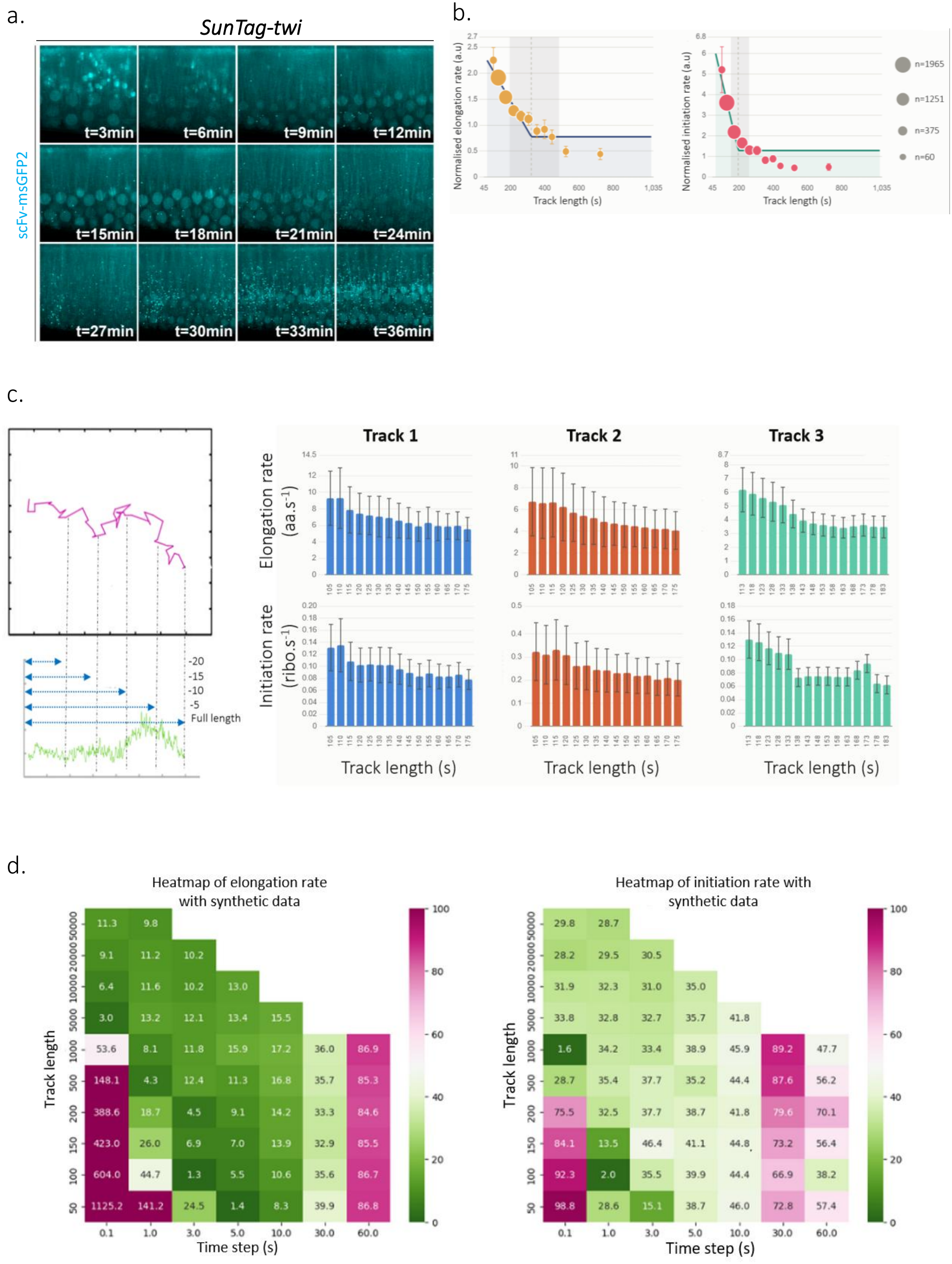
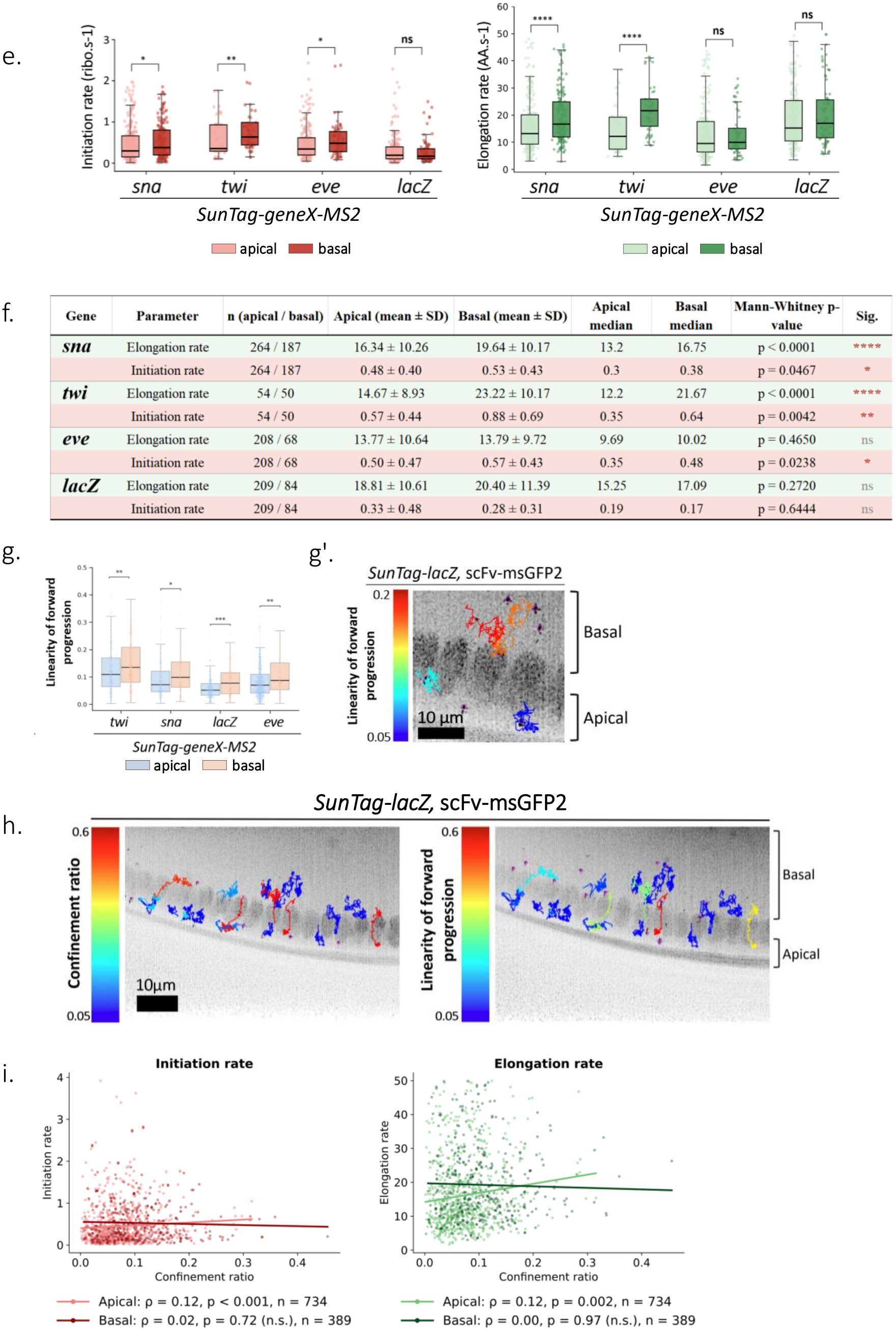
Translation kinetics differ between embryonic compartments. (a) Live monitoring of *SunTag*-*twi* polysomes (blue, labelled with scFv-msGFP2) across the mitosis between nc13 and nc14. (b) Correlation between track length and predicted initiation and elongation rates (n=number of tracks). (c) Track trimming series for three individual tracks and the corresponding predicted initiation and elongation rates. (d) Heat maps of predicted initiation and elongation rates as a function of track length, using a synthetic-data pipeline. (e–f) Predicted initiation and elongation rates for *SunTag-sna, SunTag-twi, SunTag-eve*, and *SunTag*-*lacZ* in the apical and basal compartments. (g) Linearity of forward progression for tracks in the apical and basal compartments. (g’) Representative example of *SunTag*-*lacZ* tracks. (h) Representative example of *SunTag-lacZ* polysomes migrating from the basal to the apical compartment, the color code indicates the confinement ratio (left) and linearity of forward progression (red) for each track. (i) Correlation study between translation kinetic parameters and polysome confinement ratios for all tracks *(SunTag-sna, SunTag-twi, SunTag-eve*, and *SunTag*-*lacZ)* pooled together.

**Figure S3:**
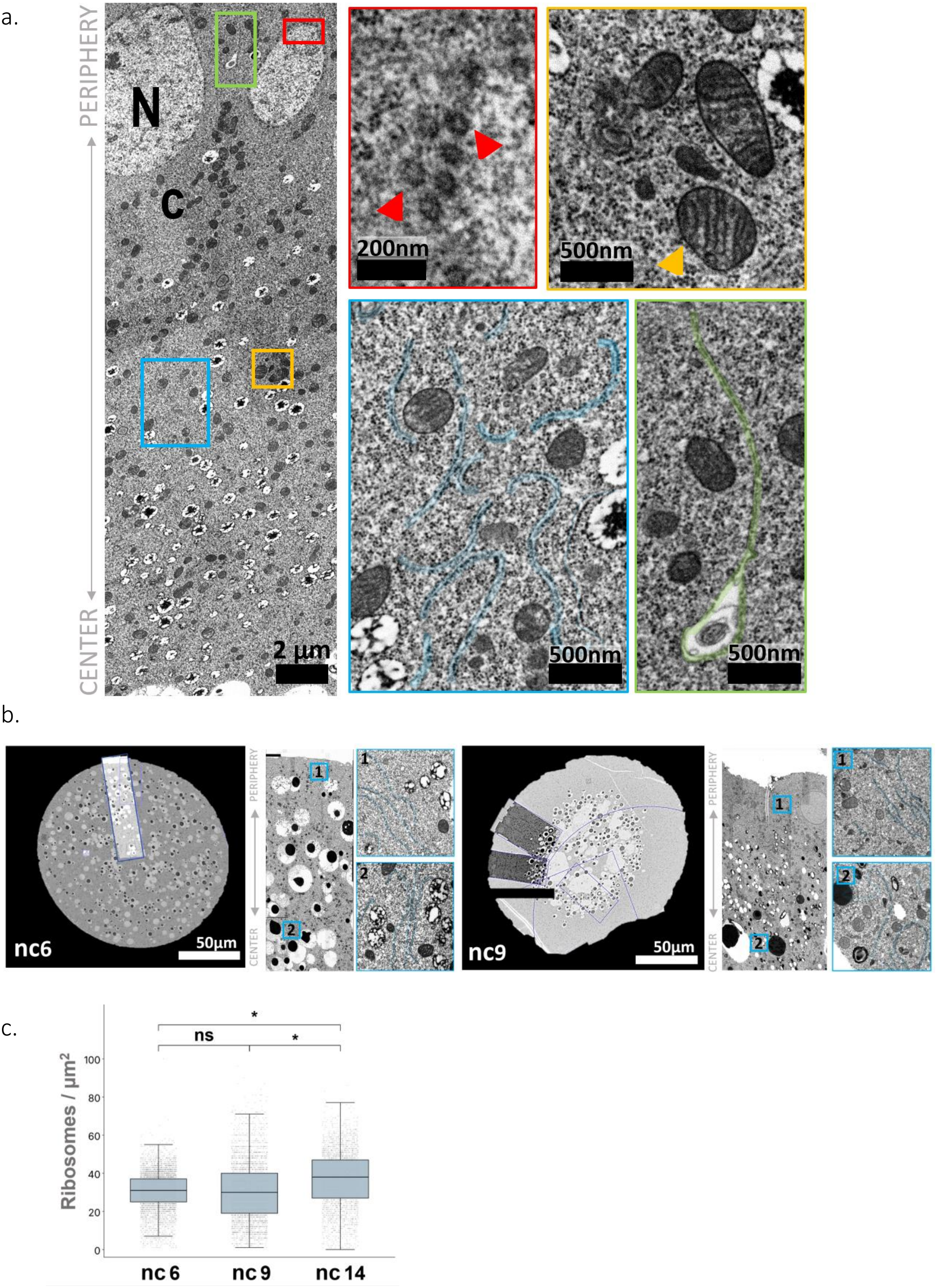
Mapping the ultrastructure of early *Drosophil*a embryo by SEM. (a) Representative examples of organelles and structures identified by SEM in a nc14 embryo. Red box, nuclear pore; yellow box, mitochondria; blue box, rough ER; green box, plasma membrane during cellularisation. (b) SEM images of transverse sections of nc6 and nc9 embryos. (c) Average ribosome density in nc6 (34.1 ribosomes/μm^2^), nc9 (33.5 ribosomes/μm^2^) and nc14 embryo (37,5 ribosomes/μm^2^), (Welch’s t-test with Bonferroni correction *p < 0.05).

**Figure S4:**
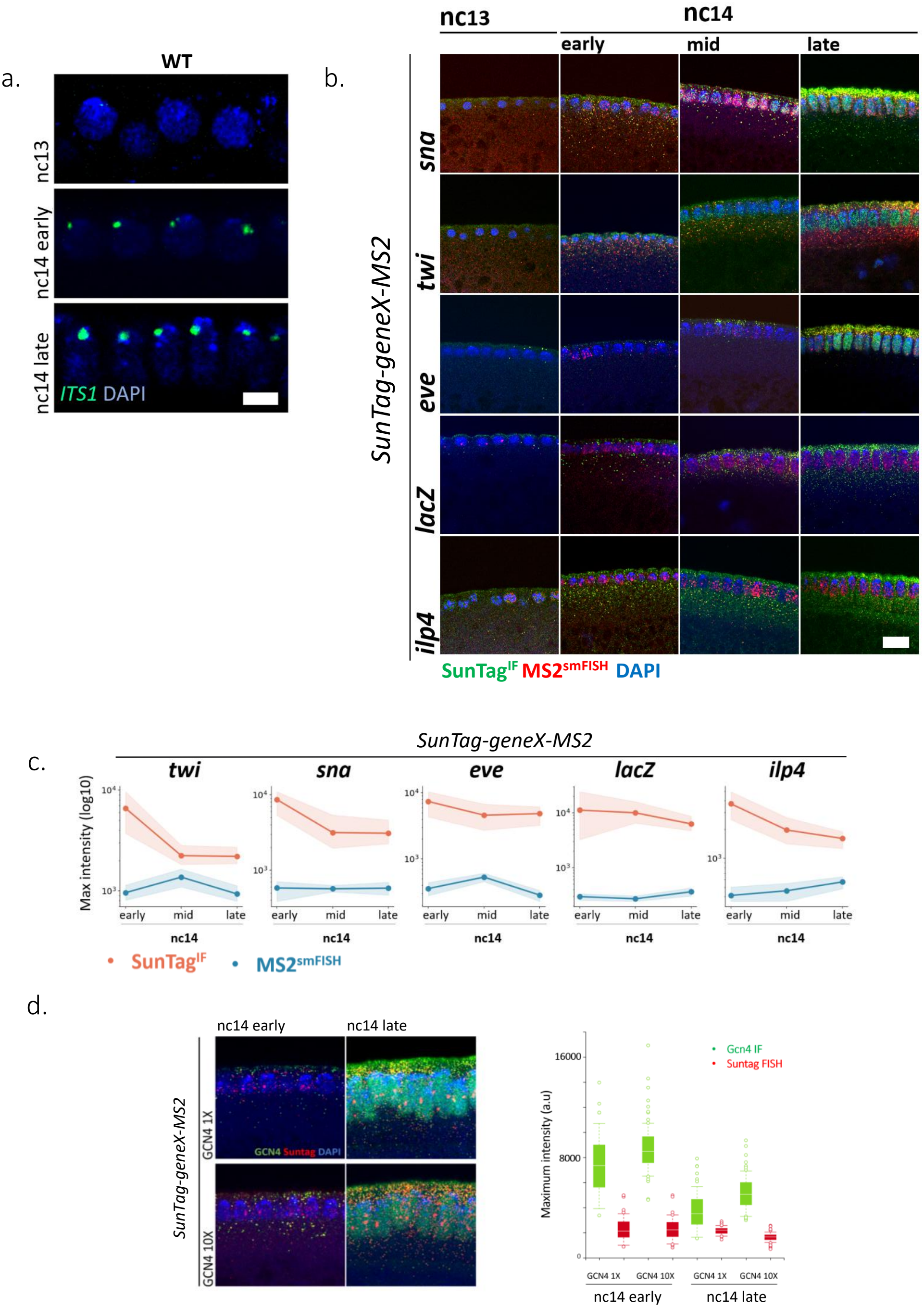
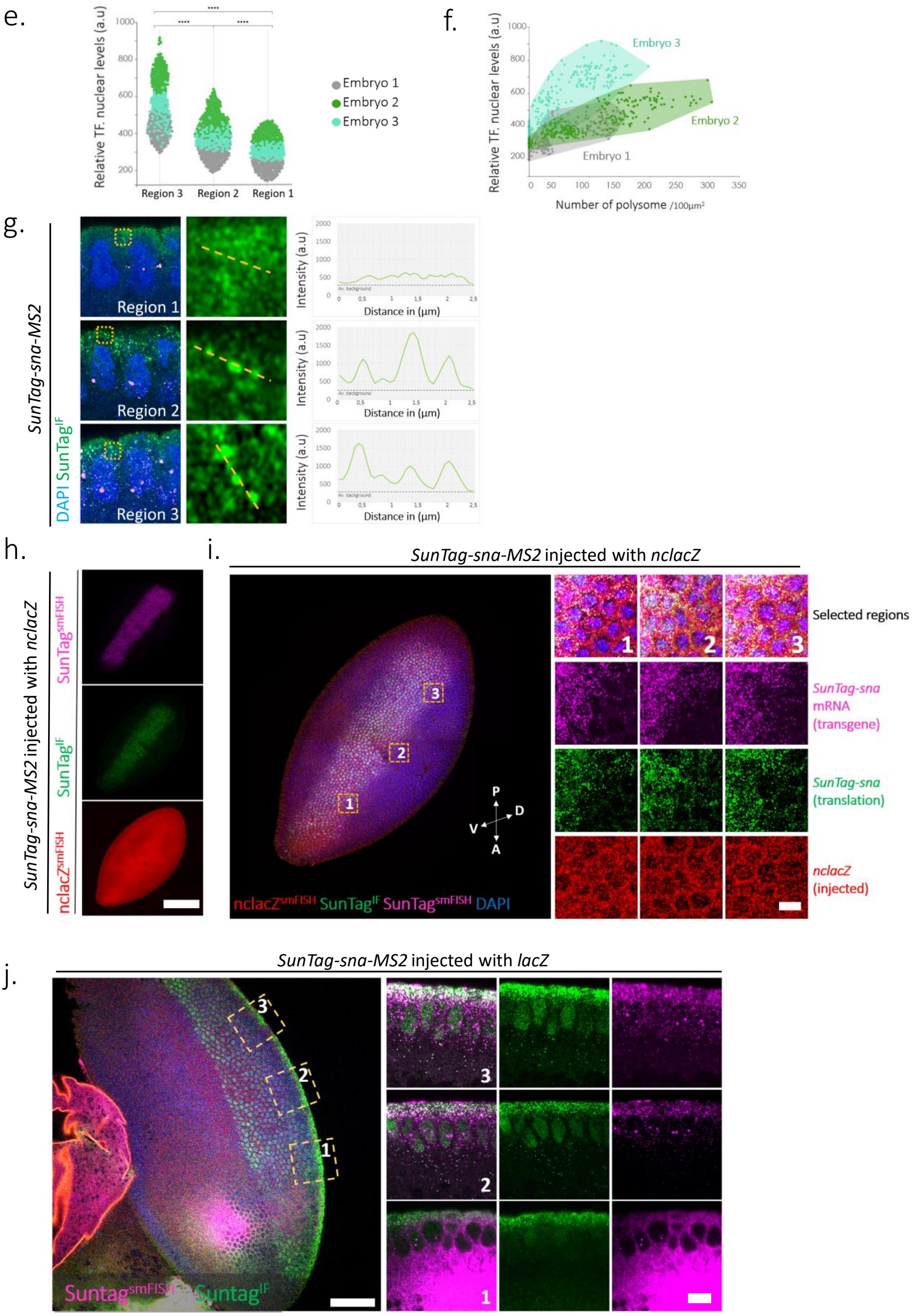
Monitoring translation during ZGA. (a) FISH with ITS1 probes in nc13 and nc14 embryos (scale bar: 10 μm) (b) SunTag IF and MS2-smFISH detection of polysomes in embryos expressing the *SunTag-sna, SunTag-twi, SunTag-eve, SunTag-ilp4* or the *SunTag-lacZ* transgene. Typical images are shown from embryos fixed during ZGA, in nc13 and nc14. (c) Changes in maximum SunTag IF intensity and MS2-smFISH intensity during early, mid, and late nc14. (d) SunTag IF detection and maximum-intensity quantification using different concentrations of the SunTag antibody. (e) SunTag-Sna nuclear levels in nuclei located at different distances from the injection spot in the regions 1, 2 and 3 (n = 305, 365 and 314 areas in region 1, 2 and 3 respectively, (100 µm^2^ each). Mann-Whitney U test with Bonferroni correction *\*\*\*\**p < 0.0001). (f) Correlation between abundancy of polysomes and Suntag-Sna nuclear levels per regions. (g) Representative examples of polysome intensity above the fluorescent background for each region. (h) *nclacZ* mRNA was injected into embryos expressing the *-SunTag -sna* transgene. SunTag IF and smFISH were performed 30 min after injection (scale bar: 100 μm). (i) Representative regions of *nclacZ* mRNA-injected embryos. Each region is partially overlapping with the *SunTag-sna* expression pattern (A, anterior; P, posterior; V, ventral; D, dorsal; scale bar: 10 μm). (j) Image of a representative *SunTag*-*sna* transgenic embryo injected with *SunTag*-*lacZ* mRNA and fixed 10 min after injection (scale bar: 50 μm) with zoomed proximal (1), intermediate (2), and distal (3) regions (scale bar: 10 μm).

