## Supplemental Table 1 for "Ribosome availability shapes translation in space and time during embryogenesis"

### Supplementary tables

#### Table 1.

***UA = uranyle acetate***

| Day 1 | | | | | | | | |
|---|---|---|---|---|---|---|---|---|
| **tep name** | **Step number** | **Time** | **Watts** | **Vent time (sec)** | **Vac time (sec)** | **Set vac (inch of Mercury)** | **load cooler T(°C)** | **user prompt** |
| Buffer Rinse | 1 | 40 sec | 250 | 0 | 0 | 0 | 30 | yes |
| Buffer Rinse | 2 | 40 sec | 250 | 0 | 0 | 0 | 30 | yes |
| Buffer Rinse | 3 | 40 sec | 250 | 0 | 0 | 0 | 30 | yes |
| OsO4 ON | 4 | 2 min | 100 | 30 | 30 | 20 | 30 | yes |
| OsO4 OFF | 5 | 2 min | 0 | 30 | 30 | 20 | 30 | No |
| OsO4 ON | 6 | 2 min | 100 | 30 | 30 | 20 | 30 | No |
| OsO4 OFF | 7 | 2 min | 0 | 30 | 30 | 20 | 30 | No |
| OsO4 ON | 8 | 2 min | 100 | 30 | 30 | 20 | 30 | No |
| OsO4 OFF | 9 | 2 min | 0 | 30 | 30 | 20 | 30 | No |
| OsO4 ON | 10 | 2 min | 100 | 30 | 30 | 20 | 30 | No |
| water Rinse | 11 | 40 sec | 250 | 0 | 0 | 0 | 30 | yes |
| water Rinse | 12 | 40 sec | 250 | 0 | 0 | 0 | 30 | yes |
| water Rinse | 13 | 40 sec | 250 | 0 | 0 | 0 | 30 | yes |
| **Overnight in 2% AcU 4°C then heat 10 min at 37°C (without washing)** | | | | | | | | |
| **Day 2** | | | | | | | | |
| **Step name** | **step number** | **time min** | **watts** | **vent time** | **vac time** | **set vac** | **load cooler T°** | yes |
| UA ON | 1 | 2 min | 100 | 30 | 30 | 20 | 30 | yes |
| UA OFF | 2 | 2 min | 0 | 30 | 30 | 20 | 30 | No |
| UA ON | 3 | 2 min | 100 | 30 | 30 | 20 | 30 | No |
| UA OFF | 4 | 2 min | 0 | 30 | 30 | 20 | 30 | No |
| UA ON | 5 | 2 min | 100 | 30 | 30 | 20 | 30 | No |
| UA OFF | 6 | 2 min | 0 | 30 | 30 | 20 | 30 | No |
| UA ON | 7 | 2 min | 100 | 30 | 30 | 20 | 30 | No |
| water Rinse | 8 | 40 sec | 250 | 0 | 0 | 0 | 30 | yes |
| water Rinse | 8 | 40 sec | 250 | 0 | 0 | 0 | 30 | yes |
| water Rinse | 9 | 40 sec | 250 | 0 | 0 | 0 | 30 | yes |
| Acetonitrile 50% | 10 | 40 sec | 250 | 0 | 0 | 0 | 30 | yes |
| Acetonitrile 70% | 11 | 40 sec | 250 | 0 | 0 | 0 | 30 | yes |
| Acetonitrile 80% | 12 | 40 sec | 250 | 0 | 0 | 0 | 30 | yes |
| Acetonitrile 90% | 13 | 40 sec | 250 | 0 | 0 | 0 | 30 | yes |
| Acetonitrile 100% | 14 | 40 sec | 250 | 0 | 0 | 0 | 30 | yes |
| Acetonitrile 100% | 15 | 40 sec | 250 | 0 | 0 | 0 | 30 | yes |
| Acetonitrile 100% | 16 | 40 sec | 250 | 0 | 0 | 0 | 30 | yes |
| Resin 50% | 17 | 3 min | 150 | 30 | 30 | 20 | 30 | yes |
| Resin 75% | 18 | 3 min | 150 | 30 | 30 | 20 | 30 | yes |
| Resin 100% | 19 | 3 min | 150 | 30 | 30 | 20 | 30 | yes |
| Resin 100% | 20 | 3 min | 150 | 30 | 30 | 20 | 30 | yes |
